# Interregional cofluctuations track linguistic predictability during naturalistic comprehension

**DOI:** 10.64898/2026.11.29.769991

**Authors:** Baihan Lyu, Guojun Lin, Guowei Wu, Xiuyi Wang, Yi Du

**Affiliations:** State Key Laboratory of Cognitive Science and Mental Health, Institute of Psychology, Chinese Academy of Sciences, Beijing, China; Department of Psychology, University of Chinese Academy of Sciences, Beijing, China

**Keywords:** naturalistic language comprehension, surprisal, entropy reduction, interregional cofluctuations, fMRI

## Abstract

Understanding language involves predicting upcoming words and updating expectations as new information arrives. Although regional brain responses to linguistic prediction are well established, whether they adequately characterize prediction-related activity across distributed brain networks remains unknown. Here, we examined whether interregional cofluctuations—the moment-to-moment joint fluctuations of activity between brain regions—provide additional information about linguistic prediction. Using a large language model, we quantified two complementary aspects of prediction: surprisal, the unexpectedness of an incoming word, and entropy reduction, the decrease in uncertainty about upcoming words. Using naturalistic story-listening fMRI, we found that pairwise neural activity features captured variation in both predictive measures that was not explained by regional linear models. This finding was reproduced in two additional datasets spanning Chinese and English narratives. Regional responses to linguistic prediction primarily involved auditory and language networks, whereas prediction-related cofluctuations extended to broader networks, including connections involving the default mode network and auditory network. Specifically, cofluctuations between the auditory and default mode networks decreased when incoming words were more unexpected given the preceding context. Together, these findings extend regional accounts of predictive processing and highlight the importance of joint neural dynamics for understanding how distributed brain systems represent information during naturalistic cognition.

## Introduction

Understanding language involves predicting upcoming words and updating expectations as speech unfolds. Previous studies have shown that linguistic predictability shapes neural responses in auditory and language-related regions (1, 2, 3). However, language comprehension likely relies on coordinated activity across multiple brain regions, rather than the independent contributions of individual regions. How linguistic prediction is represented through such distributed neural activity remains poorly understood. In particular, whether examining interactions between brain regions can reveal neural signatures of linguistic prediction beyond those captured by regional responses remains an open question.

Previous studies have shown that narrative comprehension involves dynamic changes in functional connectivity (4) and that distributed brain networks jointly represent different levels of linguistic information (5). These findings suggest that linguistic prediction may influence not only regional activity but also the relationships between regions. Examining these relationships may therefore reveal aspects of predictive processing that remain hidden in regional analyses.

One approach to examining these relationships is edge time series, which characterize how the activity of two brain regions fluctuates together over time (6). Specifically, an edge time series is calculated as the pointwise product of standardized blood oxygen level-dependent (BOLD) signals from two regions. These pairwise signals capture patterns of joint activity that are not explicitly represented by additive linear models of regional responses (7). Previous studies have linked edge cofluctuations to attention, surprise, and social judgments (8, 9, 10). However, whether these joint fluctuations reflect linguistic prediction during continuous comprehension, and whether they capture predictive information beyond regional linear models, remains unknown.

Naturalistic narratives provide an opportunity to investigate this question as linguistic expectations continuously evolve. We focused on two complementary aspects of linguistic prediction. Surprisal quantifies how unexpected an incoming word is given the preceding context (11), whereas entropy reduction has been proposed as a measure of changes in predictive uncertainty (12, 13); here we operationalized it as the change in model-derived predictive entropy across successive words. Using a large language model, we estimated these quantities during continuous story listening to examine whether regional and joint neural activity track the unexpectedness of incoming information and the updating of predictive uncertainty.

Here, we investigated the regional and distributed neural representations of linguistic prediction using naturalistic story-listening fMRI data from three samples spanning Chinese and English narratives (14, 15). We first examined how surprisal and entropy reduction were associated with regional brain activity, establishing the anatomical distribution of prediction-related responses. We then characterized prediction-related cofluctuations between brain regions to determine whether linguistic prediction was also reflected in their joint activity. Crucially, we tested whether these cofluctuations could capture variation in linguistic prediction left unexplained by regional linear models, thereby assessing their complementary predictive value. Finally, we examined the contributions of different network pairs and evaluated whether the principal findings could be reproduced across independent samples. Together, these analyses aimed to determine whether joint neural activity provides an additional perspective on how distributed brain systems represent linguistic prediction during naturalistic comprehension.

## Results

To examine whether interregional cofluctuations capture aspects of linguistic predictability beyond regional linear models, we conducted a series of analyses using naturalistic story-listening fMRI data (Fig. 1). We first characterized regional activity associated with surprisal and entropy reduction. We then extended the analysis to interregional cofluctuations to characterize the spatial organization of prediction-related joint activity. Next, we examined whether edge features captured variation in linguistic predictability left unexplained by regional linear models. Finally, we explored the contributions of different functional network pairs to residual decoding. We evaluated the consistency of these findings across three samples spanning different languages and narrative materials.

**Fig. 1.**
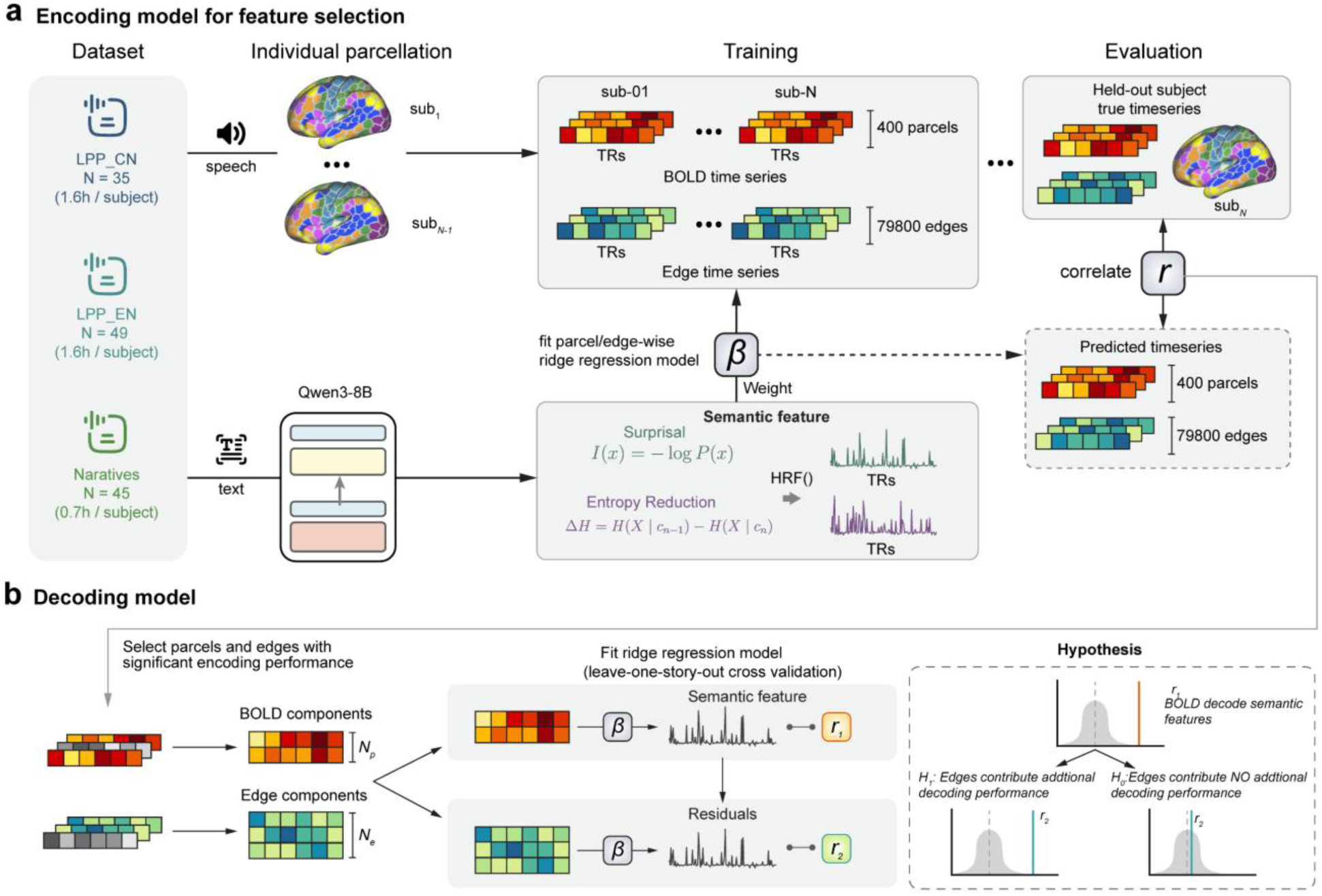
Analytical framework for examining regional and interregional representations of linguistic predictability. (A) Encoding analysis and feature selection. Naturalistic story-listening fMRI data from three samples were used to construct regional BOLD time series and interregional edge time series. Surprisal and entropy reduction were derived from Qwen3-8B and convolved with a canonical hemodynamic response function (HRF). Separate encoding models were trained to predict regional BOLD and edge time series from each linguistic measure and evaluated using leave-one-subject-out cross-validation. Parcels and edges showing significant encoding performance (P < 0.01, uncorrected) were selected for subsequent decoding analyses. (B) Regional and residual decoding. Regional decoding models predicted each linguistic measure from selected parcel-wise BOLD signals. Edge-based decoding models predicted the residuals left unexplained by the regional models. For both analyses, decoding performance was compared with that obtained using equally sized sets of randomly selected features.

### Regional activity associated with linguistic predictability

We first examined which brain regions are sensitive to linguistic predictability during naturalistic comprehension. We focused on two aspects of linguistic prediction: surprisal, which quantifies the unexpectedness of an incoming word given its preceding context, and entropy reduction, which captures changes in predictive uncertainty across successive words. To characterize their regional neural correlates, we constructed separate encoding models that predicted BOLD activity in each of the 400 cortical parcels from either surprisal or entropy reduction while accounting for word-event-related effects.

Across all three samples, the auditory and language networks ranked first and second, respectively, in the proportion of parcels showing associations with surprisal. Within the auditory network, these proportions were 50.0%, 70.0%, and 70.0% in LPP Chinese, LPP English, and Narratives, respectively. The corresponding proportions within the language network were 25.0%, 18.2%, and 27.3% (P < 0.01, uncorrected; Fig. 2 and SI Appendix, Fig. S2). Significant associations were observed in parcels within both networks across all three samples after correction for multiple comparisons (FDR q < 0.05; SI Appendix, Fig. S3).

**Fig. 2.**
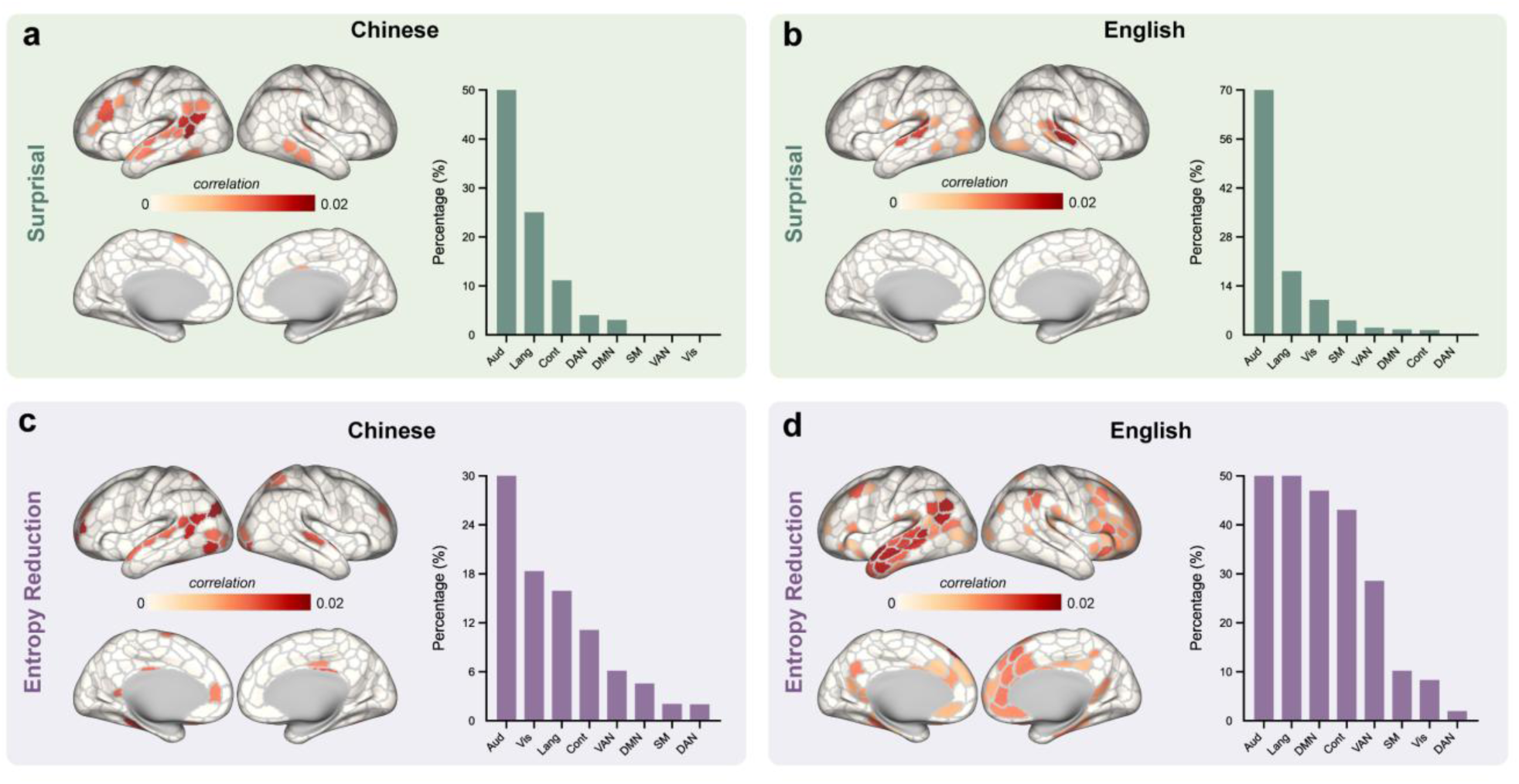
Regional associations with linguistic predictability prominently involve the auditory and language networks. (a, b) For surprisal, the auditory and language networks showed the highest and second-highest percentages of suprathreshold parcels, respectively, in both LPP Chinese and LPP English. (c, d) For entropy reduction, the auditory and language networks also showed relatively high percentages of suprathreshold parcels. In each panel, cortical maps show the spatial distribution of parcels passing the encoding threshold (P < 0.01, uncorrected), with color indicating encoding accuracy (Pearson’s r). Bar plots show the percentage of suprathreshold parcels relative to the total number of parcels within each functional network. Corresponding results for Narratives are shown in SI Appendix, Fig. S2.

For entropy reduction, the auditory and language networks also ranked among the top two networks in two of the three samples. Within the auditory network, the proportions of parcels showing associations with entropy reduction were 30.0%, 50.0%, and 40.0% in LPP Chinese, LPP English, and Narratives, respectively. The corresponding proportions within the language network were 15.9%, 50.0%, and 6.8% (P < 0.01, uncorrected; Fig. 2 and SI Appendix, Fig. S2). Significant associations were observed in parcels within the language and default mode networks in both LPP samples but were restricted to the auditory network in Narratives (FDR q < 0.05; SI Appendix, Fig. S3).

Together, these results highlight the involvement of the auditory and language networks in both aspects of linguistic prediction.

### Interregional cofluctuations associated with linguistic predictability

We next examined whether linguistic predictability was associated with joint fluctuations in activity between brain regions. To quantify interregional cofluctuations, we constructed edge time series by multiplying the standardized BOLD signals of each pair of cortical parcels at each time point. Positive edge values indicate that two regions deviate from their respective mean activity levels in the same direction, whereas negative values indicate deviations in opposite directions. Larger absolute values indicate a greater magnitude of joint fluctuations. Edge time series were then modeled as a function of surprisal and entropy reduction using separate encoding models to characterize the network organization of prediction-related cofluctuations.

Surprisal was associated with interregional cofluctuations across multiple functional networks. In both LPP Chinese and LPP English, edges whose cofluctuation values increased with surprisal were particularly prevalent within the auditory network and between the auditory and language networks. Edges whose cofluctuation values decreased with surprisal were particularly prevalent between the auditory and default mode networks (P < 0.01, uncorrected; Fig. 3). In Narratives, surprisal-related cofluctuations showed a different spatial distribution, involving the somatomotor, ventral attention, default mode, and language networks (SI Appendix, Fig. S4).

**Fig. 3.**
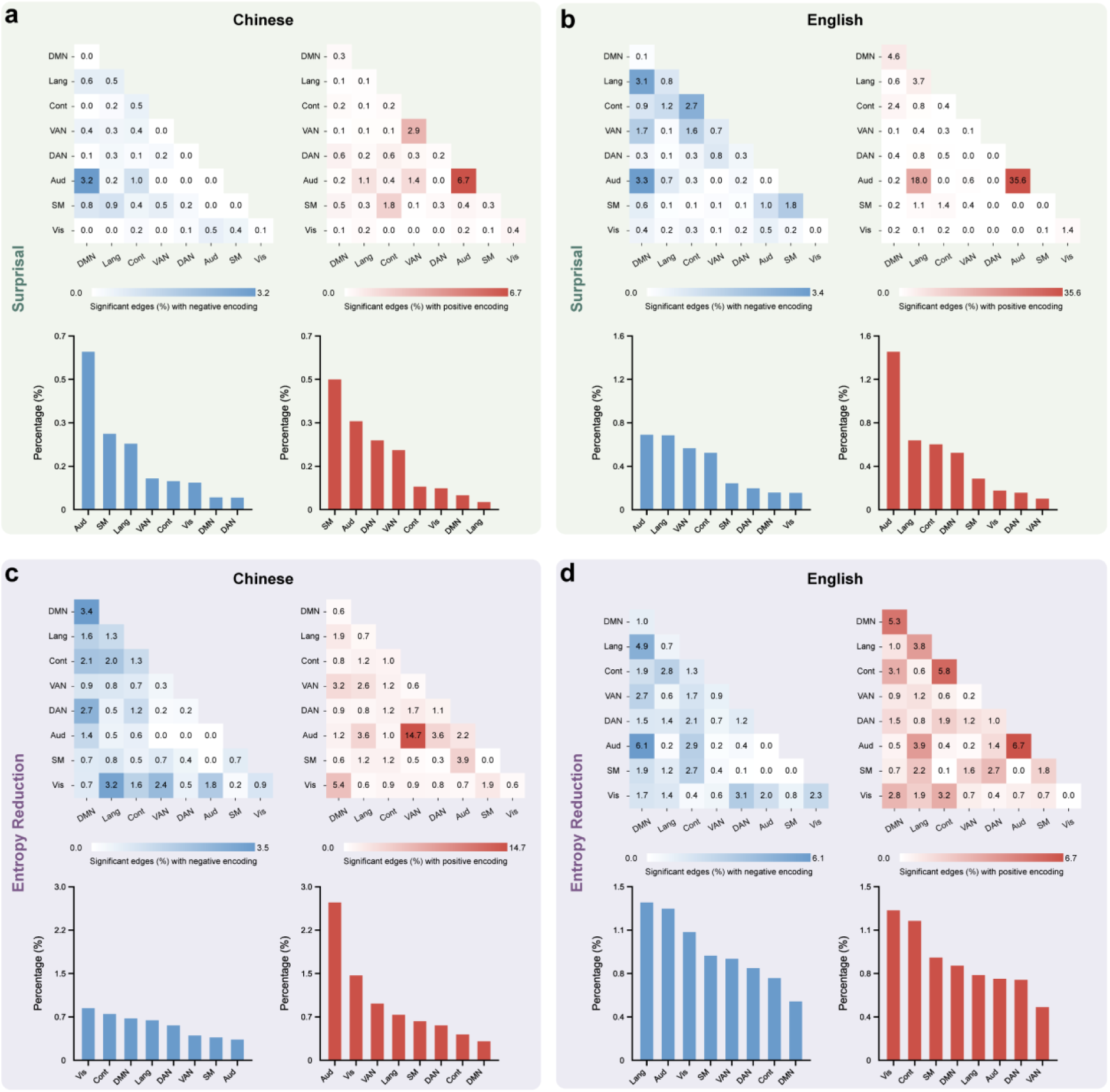
Interregional cofluctuations associated with linguistic predictability extend across multiple functional networks. (a, b) In both LPP Chinese and LPP English, edges whose cofluctuation values increased with surprisal were particularly prevalent within the auditory network and between the auditory and language networks, whereas edges whose cofluctuation values decreased with surprisal were particularly prevalent between the auditory and default mode networks. (c, d) Entropy reduction was associated with cofluctuations involving the auditory, language, default mode, and other functional networks. In each panel, heatmaps show the percentage of edges passing the encoding threshold (P < 0.01, uncorrected) relative to all possible edges within or between the corresponding networks. Red and blue indicate edges whose cofluctuation values increased and decreased with the linguistic measure, respectively. Bar plots summarize the percentage of suprathreshold edges associated with each functional network. Corresponding results for Narratives are shown in SI Appendix, Fig. S4.

To further characterize the network organization of surprisal-related cofluctuations, we tested whether the number of suprathreshold edges within each functional network pair exceeded that expected under a null model. Significant effects were observed only in LPP English, involving edges within the auditory, language, and default mode networks. Significant effects were also found between the auditory and language networks and between the default mode and control networks (FDR q < 0.05; SI Appendix, Figs. S5 and S6).

Entropy reduction was also associated with interregional cofluctuations across multiple functional networks. In both LPP English and Narratives, cofluctuation values increased with entropy reduction for edges within the auditory and default mode networks and between the auditory and language networks. In LPP Chinese, edges showing this pattern were particularly prevalent between the auditory and ventral attention networks and between the default mode and visual networks. The spatial distribution of edges whose cofluctuation values decreased with entropy reduction varied across samples (P < 0.01, uncorrected; Fig. 3 and SI Appendix, Fig. S4). At the network-pair level, significant effects involved the default mode network in both LPP English and Narratives. In LPP Chinese, significant effects for positive associations were found between the auditory and ventral attention networks and between the default mode and visual networks (FDR q < 0.05; SI Appendix, Figs. S5 and S6).

Together, these results indicate that linguistic predictability is associated with joint activity across distributed cortical networks.

### Decoding linguistic predictability beyond regional linear models

Having established that both regional activity and interregional cofluctuations were associated with linguistic predictability, we next examined whether interregional cofluctuations could capture variation in linguistic predictability left unexplained by regional linear models. We first constructed linear decoding models to predict surprisal and entropy reduction from the BOLD activity of selected cortical parcels. The differences between the observed and predicted values were calculated as residuals, representing variation not captured by the regional models. Edge-based decoding models were then constructed to predict these residuals. For both regional and edge-based decoding, we used features identified through the preceding encoding analyses. Decoding performance was quantified using Pearson correlations between predicted and observed values. Statistical significance was assessed by comparing these correlations with those obtained using equally sized sets of randomly selected features (Fig. 4).

**Fig. 4.**
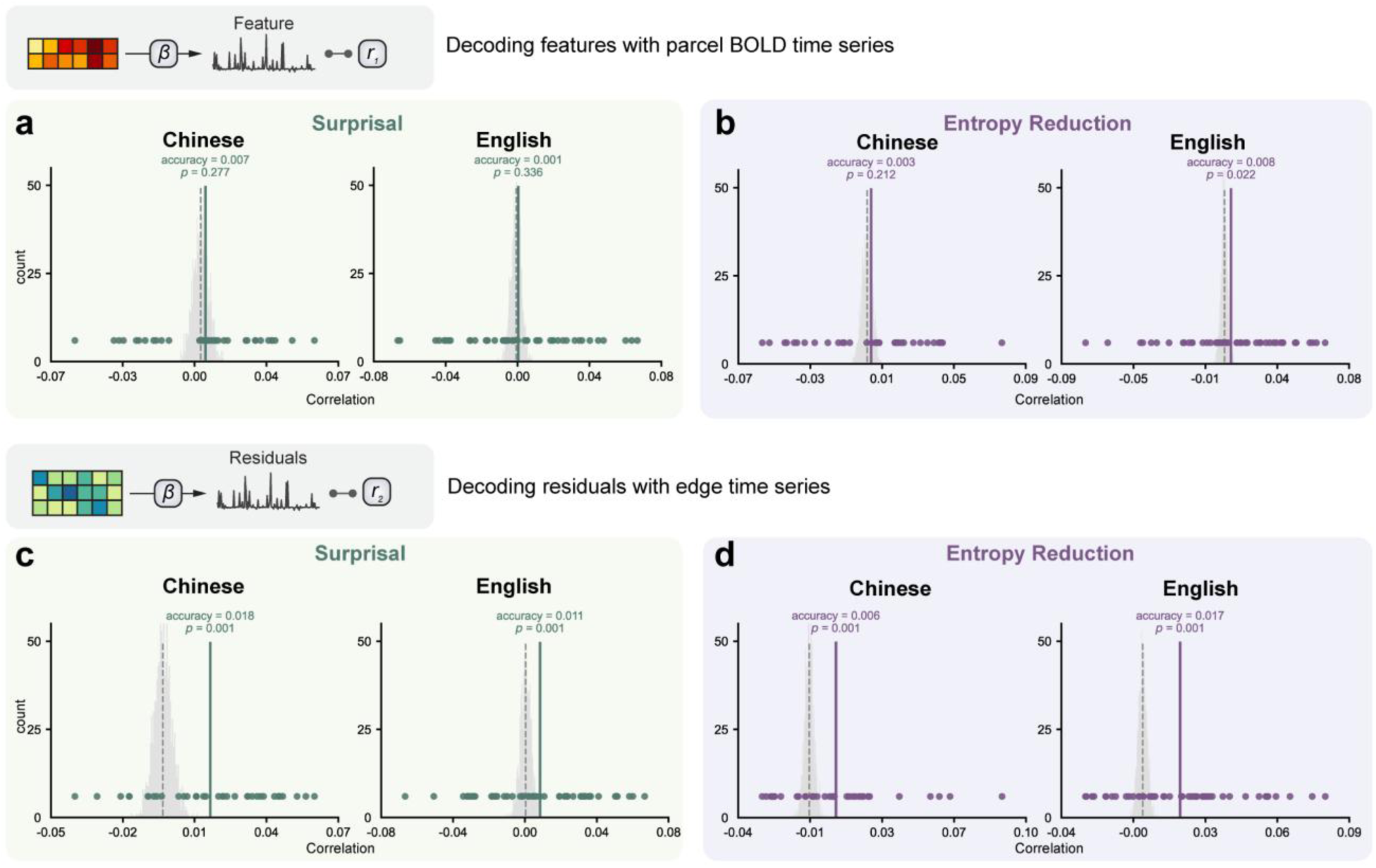
Decoding linguistic predictive measures using regional and edge features. Regional-feature models decoded surprisal and entropy reduction from parcel-wise BOLD time series, whereas edge-feature models decoded the residuals from the corresponding regional models. Reported P values reflect comparisons between selected feature sets and randomly sampled feature sets matched in size. Results for LPP Chinese and English are shown here; results for Narratives are presented in SI Appendix, Fig. S7.

For regional decoding, the advantage of encoding-selected parcels over randomly selected parcels varied across samples. Selected parcels yielded significantly higher decoding correlations for surprisal in LPP Chinese and Narratives and for entropy reduction in LPP English (Fig. 4 and SI Appendix, Fig. S7).

For residual decoding, encoding-selected edges consistently yielded higher decoding correlations than randomly selected edges across all three samples. This advantage was observed for surprisal in LPP Chinese (r = 0.018, P = 0.001), LPP English (r = 0.011, P = 0.001), and Narratives (r = 0.007, P = 0.002), as well as for entropy reduction in LPP Chinese (r = 0.006, P = 0.001), LPP English (r = 0.017, P = 0.001), and Narratives (r = 0.016, P = 0.001; Fig. 4 and SI Appendix, Fig. S7). Although the decoding correlations were small, the relative advantage of selected over randomly selected edges was consistently observed across samples.

To further explore which functional network pairs contributed to residual decoding, we selectively disrupted the temporal structure of edge time series within each network pair using phase randomization and assessed the resulting changes in decoding performance. Significant decreases in decoding performance were observed only for entropy reduction in LPP English (FDR q < 0.05). No network pair showed a consistent and significant contribution across all three samples for either linguistic measure (SI Appendix, Figs. S8 and S9).

Together, these results suggest that interregional cofluctuations may provide a complementary representation of linguistic predictability beyond the fitted regional linear models, although no specific functional network pair was identified as a consistent contributor across samples.

## Discussion

The present study examined whether interregional cofluctuations provide a complementary representation of linguistic predictability beyond regional brain activity during naturalistic comprehension. We found that regional associations with surprisal and entropy reduction prominently involved the auditory and language networks, whereas associations with interregional cofluctuations extended to a broader set of functional networks. More importantly, encoding-selected edges consistently outperformed randomly selected edges in decoding variation in both linguistic measures left unexplained by the fitted regional linear models. This relative decoding advantage was observed across three samples spanning different languages and narrative materials. These findings highlight the potential value of examining joint activity between brain regions to better characterize the neural representation of linguistic prediction.

Regional associations with linguistic predictability prominently involved the auditory and language networks, consistent with previous studies showing that these regions are sensitive to contextual predictability during language comprehension (1, 2, 3). Surprisal and entropy reduction characterize two aspects of linguistic prediction: the unexpectedness of incoming information and changes in predictive uncertainty. The involvement of auditory and language regions in both measures suggests that these aspects of prediction are closely associated with the cortical systems supporting speech perception and language comprehension. The broader spatial variability observed for entropy reduction may reflect differences in how predictive uncertainty evolves across linguistic contexts.

Interregional cofluctuations associated with linguistic predictability involved not only the auditory and language networks but also higher-order networks, including the default mode network (DMN). In both LPP samples, higher surprisal was associated with increased cofluctuation values within the auditory network and between the auditory and language networks, but decreased values between the auditory network and DMN. Given the involvement of the DMN in narrative context integration (4) and evidence for feature-related coupling across language regions (5), these findings raise the possibility that linguistic prediction involves coordination between systems processing incoming speech and those maintaining broader contextual representations. However, the spatial organization of prediction-related cofluctuations varied across samples, and no specific network pair consistently contributed to residual decoding. Furthermore, edge values may reflect shared stimulus-driven responses rather than changes in functional interactions between regions (7, 16).

The central contribution of this study lies in examining linguistic predictability through a pairwise representation of neural activity. Conventional regional linear models characterize neural activity through additive contributions from individual brain regions, whereas edge time series explicitly capture multiplicative relationships between regional signals. Two regions may exhibit similar distributions of activity across linguistic contexts but differ in their patterns of joint fluctuations. Such differences are not explicitly captured by additive regional models. Previous studies have demonstrated the utility of edge-based representations in characterizing neural correlates of attention, surprise, and social cognitive judgments (8, 9, 10). The consistent relative decoding advantage observed across our three samples extends this approach to naturalistic language comprehension and suggests that pairwise representations may complement conventional regional analyses.

Several limitations warrant consideration. First, edge features are derived from regional signals rather than constituting an independent source of neural information. Because the regional models included only selected parcels, the residual decoding results may reflect differences in regional coverage as well as pairwise representation. Moreover, decoding correlations were small, and the random-feature comparisons established a relative advantage rather than decoding above a no-association null. Feature selection used the available narrative data before run/story-level decoding validation; potential dependencies in residual construction also limit conclusions about out-of-sample predictive performance. The decoding comparisons should therefore be interpreted as exploratory. Second, surprisal and entropy reduction were derived from a single language model and examined separately, leaving their unique neural associations and potential contributions of other acoustic and linguistic properties unresolved. Finally, the temporal resolution of fMRI precludes a clear distinction between anticipatory prediction and subsequent information processing. Addressing these limitations will help clarify how regional and interregional representations jointly characterize predictive processing during naturalistic language comprehension.

## Conclusion

In conclusion, our findings suggest that linguistic predictability is reflected not only in the activity of individual brain regions but also in their joint fluctuations. Interregional cofluctuations may provide a complementary representation of linguistic predictability beyond conventional regional linear models. By extending the investigation of linguistic prediction from regional activity to joint neural dynamics, this study offers a broader perspective on how distributed brain systems support naturalistic language comprehension.

## Materials and Methods

We analyzed two publicly available naturalistic story-listening fMRI datasets: the Le Petit Prince (LPP) fMRI corpus (14) and the Narratives dataset (15). Both datasets are available on OpenNeuro (LPP: ds003643, version 2.0.0; Narratives: ds002345, version 1.1.4). The LPP dataset was used for the primary analyses, and the Narratives dataset was used to assess the consistency of the findings in an independent sample.

### Le Petit Prince (LPP) fMRI dataset Participants

The LPP dataset included 84 right-handed adults: 49 native English speakers (30 females; mean age = 21.3 years, SD = 3.6) and 35 native Chinese speakers (15 females; mean age = 19.3 years, SD = 1.6). All participants reported no history of neurological or psychiatric disorders that could compromise cognitive function.

### Stimuli

The stimuli consisted of English and Chinese audiobook versions of Le Petit Prince, lasting 94 and 99 min, respectively. The English version was translated by David Wilkinson and narrated by Karen Savage. The Chinese version was narrated by a professional female broadcaster.

### Procedure

Participants listened to the complete audiobook in their native language while multi-echo fMRI data were acquired. The audiobook was divided into nine scanning runs of approximately 10 min each. During the first chapter, illustrations from the original book were presented to facilitate comprehension. After each run, participants answered four comprehension questions, yielding 36 questions in total. The entire scanning session lasted approximately 2.5 h. Further details are provided in the original dataset publication (14).

### MRI data acquisition

MRI data were acquired using a 3 T GE Discovery MR750 scanner with a 32-channel head coil. T1-weighted anatomical images were acquired using a magnetization-prepared rapid gradient-echo (MPRAGE) sequence with an in-plane resolution of 1.0 × 1.0 mm² and a slice thickness of 1.0 mm. Functional images were acquired using a multi-echo echo-planar imaging (EPI) sequence with the same acquisition parameters for both language groups: repetition time (TR) = 2.0 s, echo times (TEs) = 12.8, 27.5, and 43 ms, flip angle = 77°, 33 axial slices, slice thickness = 3.8 mm, field of view (FOV) = 240 × 240 mm², acquisition matrix = 72 × 72, in-plane acceleration factor = 2, and voxel size = 3.75 × 3.75 × 3.8 mm³.

### Narratives dataset Participants

The sample included 45 healthy adults (32 females; mean age = 23.24 years, SD = 7.64). All participants reported normal hearing and no history of neurological disorders.

### Stimuli

Four spoken stories were selected to maximize the number of participants who listened to the same set of stimuli: Pie Man (PNI) (∼7 min), Running from the Bronx (∼9 min), I Knew You Were Black (∼13 min), and The Man Who Forgot Ray Bradbury (∼14 min). The first two stories were told by Jim O’Grady and recorded during MRI scanning using a noise-cancelling microphone. The latter two stories were professionally recorded: I Knew You Were Black was told by Carol Daniel, and The Man Who Forgot Ray Bradbury was written and read by Neil Gaiman.

### Procedure

Participants listened attentively to the stories while remaining still and keeping their eyes open during fMRI scanning. Each story was presented in a separate scanning run, with a total listening duration of approximately 43 min. After scanning, participants were debriefed and completed a comprehension questionnaire for each story. Further details are provided in the original dataset publication (15).

### MRI data acquisition

MRI data were acquired using a 3 T Siemens Magnetom Prisma scanner with a 64-channel head coil at the Princeton Neuroscience Institute (PNI). T1-weighted anatomical images were acquired using a high-resolution MPRAGE sequence (TR = 2530 ms, TE = 3.3 ms, inversion time [TI] = 1100 ms, flip angle = 7°, voxel size = 1.0 × 1.0 × 1.0 mm³, acquisition matrix = 256 × 256, FOV = 176 × 256 × 256 mm³). T2-weighted anatomical images were acquired with the following parameters: TR = 3200 ms, TE = 428 ms, flip angle = 120°, and voxel size = 1.0 × 1.0 × 1.0 mm³. Functional images were acquired using a gradient-echo EPI sequence with a multiband acceleration factor of 3 (TR = 1500 ms, TE = 31 ms, flip angle = 67°, voxel size = 2.5 × 2.5 × 2.5 mm³, acquisition matrix = 96 × 96, FOV = 240 × 240 mm², 48 axial slices).

### MRI data preprocessing

Structural and functional MRI data from both datasets were preprocessed using fMRIPrep 22.0.1 (RRID:SCR_016216) (17). T1-weighted anatomical images underwent bias-field correction, skull stripping, and tissue segmentation. Cortical surfaces were reconstructed using FreeSurfer 7.2.0. Functional images were corrected for head motion and slice timing. For multi-echo acquisitions, signals from different echoes were optimally combined based on voxel-wise T2* estimates (18). Functional images were aligned to each participant’s T1-weighted anatomical image using boundary-based registration and projected onto the fsaverage cortical surface. Spatial transformations were combined to minimize interpolation. Nuisance regressors and motion-outlier indicators were also generated during preprocessing.

Functional data were further processed using XCP-D (19). For each run, nuisance signals were removed using a 36-parameter regression model that included head motion parameters and global, white matter, and cerebrospinal fluid signals, together with their temporal derivatives and squared terms (20, 21, 22). Functional data also underwent despiking, band-pass filtering (0.01–0.08 Hz), and surface-based spatial smoothing using a Gaussian kernel with a full width at half maximum (FWHM) of 6 mm.

### Cortical parcellation and network definition

The cortex was divided into 400 parcels using the Kong400 group-level atlas, which was derived from resting-state fMRI data from the Human Connectome Project using a gradient-based multi-session hierarchical Bayesian model (gMS-HBM) (23). The atlas assigns the 400 cortical parcels to 17 functional networks and provides a common parcellation across participants. For each participant, parcel-level BOLD time series were obtained by averaging the signals across all vertices within each parcel.

To explicitly identify the language network, we refined the original network assignments using publicly available functional language localizer ROIs (24). These ROIs were transformed from MNI space to the fsLR-32k cortical surface. For each cortical parcel, we calculated the percentage of vertices overlapping with the language ROIs. Parcels with more than 80% overlap were reassigned to the language network, while the remaining parcels retained their original network assignments.

For network-level analyses, we combined related subnetworks from the original atlas to obtain eight functional networks: auditory (Aud), language (Lang), visual (Vis), somatomotor (SM), dorsal attention (DAN), ventral attention (VAN), control (Cont), and default mode (DMN) networks. Specifically, subnetworks A, B, and C were combined for the visual, control, and default mode networks, and subnetworks A and B were combined for the somatomotor, dorsal attention, and ventral attention networks. The resulting network assignments are shown in SI Appendix, Fig. S1.

### Model-based measures of linguistic predictability

We quantified two aspects of linguistic prediction using the pretrained Qwen3-8B language model (25): surprisal and entropy reduction. The same model checkpoint and tokenizer were used for all three samples. Linguistic features were extracted from the annotated story transcripts using a maximum preceding context of 1,024 tokens. Each word was represented by one or more subtokens.

Surprisal quantifies the unexpectedness of an incoming word given its preceding context. At each subtoken position, surprisal was calculated as the negative base-2 logarithm of the conditional probability of the observed subtoken. Word-level surprisal was obtained by summing surprisal across all subtokens comprising the word (26).

Predictive entropy quantifies the uncertainty of the model’s prediction about upcoming linguistic information. At each subtoken position, predictive entropy was calculated as the Shannon entropy of the probability distribution over possible next subtokens. Word-level predictive entropy was obtained by averaging entropy across the subtokens comprising each word. Entropy reduction was then calculated as the difference between the predictive entropy of the preceding word and that of the current word. Positive values indicate a decrease in predictive uncertainty, whereas negative values indicate an increase.

To align these linguistic measures with the fMRI data, we constructed separate event time series for surprisal and entropy reduction at a temporal resolution of 10 ms. Each word was represented by an impulse at its offset time, with its amplitude corresponding to the linguistic measure. An additional word-event time series was constructed using unit-amplitude impulses at word offset times. Values falling within the same time bin were summed. All three time series were convolved with a canonical hemodynamic response function (HRF) using the SPM formulation and sampled at the repetition time (TR) of each dataset (2 s for LPP and 1.5 s for Narratives).

### Parcel-level encoding models

To identify cortical regions associated with linguistic predictability, we constructed separate encoding models to predict parcel-level BOLD time series from HRF-convolved surprisal or entropy reduction.

To account for neural responses associated with word events, we first fitted an encoding model using the HRF-convolved word-event regressor as the predictor. The predicted BOLD time series were subtracted from the observed time series. The resulting out-of-fold residuals were used as the dependent variables in subsequent encoding models for surprisal and entropy reduction.

Encoding models were implemented using ridge regression and evaluated using nested leave-one-subject-out cross-validation. In each outer fold, one participant was held out for testing. The remaining participants were used to select the optimal regularization parameter (α) through inner leave-one-subject-out cross-validation. Twenty logarithmically spaced candidate values ranging from 10⁻⁵ to 10⁵ were evaluated. Within each inner fold, time series from the training participants were concatenated along the temporal dimension. The α yielding the highest mean encoding accuracy across parcels and validation participants was selected. The model was then refitted using all participants in the outer training set and evaluated on the held-out participant.

Encoding accuracy was quantified as Pearson’s correlation between the predicted and observed time series.

Group-level encoding accuracy was obtained by averaging correlations across participants.

Statistical significance was assessed using phase randomization (27). For each held-out participant, the HRF-convolved linguistic regressor was phase-randomized to disrupt its temporal alignment with neural activity while preserving its power spectrum. The encoding weights estimated from the original training data were applied to the randomized regressor to generate surrogate predictions. Pearson correlations between the surrogate predictions and observed time series were calculated. This procedure was repeated 1,000 times, and correlations were averaged across participants for each iteration to construct a group-level null distribution. Empirical P values were obtained by comparing the observed encoding accuracy with this null distribution.

Parcels with P < 0.01 (uncorrected) were selected for subsequent decoding analyses. False discovery rate (FDR) correction was additionally applied across the 400 parcels to identify statistically significant regional associations (q < 0.05).

### Construction of edge time series

To characterize moment-to-moment joint fluctuations in activity between cortical parcels, we constructed edge time series following the edge-centric framework (6). The analysis was implemented in Python using custom functions adapted from the original MATLAB scripts.

The BOLD time series of each parcel was first standardized (z-scored) across time. For each pair of parcels, an edge time series was constructed by multiplying their standardized BOLD signals at each time point. This procedure yielded 79,800 unique edge time series across the 400 cortical parcels.

Each edge value represents the instantaneous cofluctuation between two parcels. Positive values indicate that both signals deviate from their respective temporal means in the same direction, whereas negative values indicate deviations in opposite directions. Larger absolute values indicate a greater magnitude of joint fluctuations. Unlike conventional functional connectivity, which summarizes the correlation between two regional time series over a specified interval, edge time series characterize joint fluctuations at the temporal resolution of individual TRs.

### Edge-level encoding models

To identify interregional cofluctuations associated with linguistic predictability, we constructed separate encoding models to predict edge time series from HRF-convolved surprisal or entropy reduction. Model training, cross-validation, word-event regression, and phase-randomization testing followed the same procedures as those used for parcel-level encoding.

Edges with P < 0.01 (uncorrected) were selected for subsequent decoding analyses. Selected edges were classified according to the sign of their group-level encoding weights. Positive weights indicate that edge values increase with the linguistic measure, whereas negative weights indicate that edge values decrease with the linguistic measure.

To characterize the network distribution of prediction-related cofluctuations, we calculated the percentage of selected edges within each functional network pair relative to the total number of possible edges for that pair. Statistical significance was assessed at the network-pair level. For each edge, participant-level encoding correlations were Fisher z-transformed and subjected to a one-sample t-test against zero in the positive direction.

Within each of the 36 intra- and inter-network pairs, the number of edges exceeding a threshold of t > 3 was counted separately for edges with positive and negative encoding weights.

Null distributions of suprathreshold edge counts were constructed using the phase-randomization results. In each of 10,000 iterations, one surrogate encoding accuracy was randomly sampled from the 1,000 phase-randomization results for each participant. The resulting correlations were Fisher z-transformed and subjected to the same statistical procedure. The observed edge counts were compared with their corresponding null distributions to obtain empirical P values. FDR correction was applied across the 36 network pairs separately for positive and negative encoding weights (q < 0.05).

### Parcel-level and residual decoding

To examine whether interregional cofluctuations captured variation in linguistic predictability left unexplained by parcel-level activity, we conducted two successive decoding analyses.

First, parcel-level decoding models were constructed to predict HRF-convolved surprisal and entropy reduction from the BOLD time series of encoding-selected parcels. Separate ridge regression models were fitted for each participant and linguistic measure. Decoding performance was evaluated using leave-one-run-out cross-validation for the LPP samples and leave-one-story-out cross-validation for Narratives. In each outer fold, the optimal regularization parameter was selected through inner cross-validation using the remaining runs or stories. The model was then refitted on the training data and evaluated on the held-out run or story.

Second, regional prediction residuals were obtained by subtracting the out-of-fold predictions of the parcel-level models from the observed linguistic time series. Separate ridge regression models were constructed to predict these residuals from encoding-selected edge time series. Model training and hyperparameter selection followed the same cross-validation procedure as parcel-level decoding.

For both analyses, decoding accuracy was quantified as Pearson’s correlation between the predicted and observed target time series.

To assess whether encoding-selected features provided a relative decoding advantage, we compared their decoding performance with that obtained using randomly selected features. For parcel-level decoding, randomly selected parcels were used to predict each linguistic measure. For residual decoding, randomly selected edges were used to predict the regional prediction residuals. For each analysis, 1,000 random feature sets were sampled, each containing the same number of features as the corresponding encoding-selected set. Empirical P values were obtained by comparing the decoding accuracy of the selected features with the distribution of decoding accuracies obtained from random feature sets.

### Network-pair perturbation

To assess the contribution of specific functional network pairs to residual decoding, we selectively disrupted the temporal structure of edge time series within each of the 36 network pairs using phase randomization.

For each network pair, the same random phase shifts (28) were applied to all selected edges within that pair, preserving their individual power spectra while disrupting their temporal alignment with the decoding target. Edge time series belonging to other network pairs remained unchanged. Perturbation was applied to both training and test data, and the residual decoding model was refitted using the perturbed feature set. The regularization parameter was fixed at the value obtained from the corresponding unperturbed model.

This procedure was repeated 100 times for each network pair. The perturbation effect was quantified for each participant as the difference between the mean decoding accuracy across perturbation iterations and the original decoding accuracy. Negative values indicate a decrease in decoding performance following perturbation.

Statistical significance was assessed using two-sided paired t-tests across participants. FDR correction was applied across the 36 network pairs (q < 0.05). For visualization, perturbation effects were additionally expressed as percentage changes relative to the original decoding accuracy and as differences between Fisher z-transformed decoding correlations.

## References

1. M. Heilbron, K. Armeni, J.-M. S choffelen, P. Hagoort, F. P. De Lange, A hierarchy of linguistic predictions during natural language comprehension. Proc. Natl. Acad. Sci. 119, e2201968119 (2022).

2. C. Shain, I. A. Blank, M. Van Schijndel, W. Schuler, E. Fedorenko, fMRI reveals language-specific predictive coding during naturalistic sentence comprehension. Neuropsychologia 138, 107307 (2020).

3. R. M. Willems, S. L. Frank, A. D. Nijhof, P. Hagoort, A. van den Bosch, Prediction during natural language comprehension. Cereb. Cortex 26, 2506–2516 (2016).

4. E. Simony, et al., Dynamic reconfiguration of the default mode network during narrative comprehension. Nat. Commun. 7, 12141 (2016).

5. A. Samara, Z. Zada, T. Vanderwal, U. Hasson, S. A. Nastase, Cortical language areas are coupled via a soft hierarchy of model-based linguistic features. bioRxiv [Preprint] (2025). 10.1101/2025.06.02.657491.

6. J. Faskowitz, F. Z. Esfahlani, Y. Jo, O. Sporns, R. F. Betzel, Edge-centric functional network representations of human cerebral cortex reveal overlapping system-level architecture. Nat. Neurosci. 23, 1644–1654 (2020).

7. H. Merritt, A. Mejia, R. Betzel, The dual interpretation of edge time series: Time-varying connectivity versus statistical interaction. iScience 29, 115949 (2026).

8. H. M. Jones, K. Yoo, M. M. Chun, M. D. Rosenberg, Edge-Based General Linear Models Capture Moment-to-Moment Fluctuations in Attention. J. Neurosci. 44, e1543232024 (2024).

9. Z. Zhang, M. D. Rosenberg, Brain network dynamics predict moments of surprise across contexts. *Nat*. Hum. Behav. 9, 554–568 (2025).

10. R. C. French, H. Merritt, C. Hughes, R. Betzel, A. C. Krendl, Regional activity and interregional functional connectivity uniquely contribute to social cognitive judgments during movie-watching. Netw. Neurosci. 10, 738–760 (2026).

11. R. Levy, Expectation-based syntactic comprehension. Cognition 106, 1126–1177 (2008).

12. S. L. Frank, Uncertainty reduction as a measure of cognitive load in sentence comprehension. Top. Cogn. Sci. 5, 475–494 (2013).

13. J. Hale, Uncertainty about the rest of the sentence. Cogn. Sci. 30, 643–672 (2006).

14. J. Li, et al., Le Petit Prince multilingual naturalistic fMRI corpus. Sci. Data 9, 530 (2022).

15. S. A. Nastase, et al., The “narratives” fMRI dataset for evaluating models of naturalistic language comprehension. Sci. Data 8, 250 (2021).

16. M. W. Cole, et al., Task activations produce spurious but systematic inflation of task functional connectivity estimates. NeuroImage 189, 1–18 (2019).

17. O. Esteban, et al., fMRIPrep: a robust preprocessing pipeline for functional MRI. Nat. Methods 16, 111–116 (2019).

18. S. Posse, et al., Enhancement of BOLD-contrast sensitivity by single-shot multi-echo functional MR imaging. Magn. Reson. Med. 42, 87–97 (1999).

19. K. Mehta, et al., XCP-D: A robust pipeline for the post-processing of fMRI data. Imaging Neurosci. 2, imag-2-00257 (2024). 10.1162/imag_a_00257.

20. R. Ciric, et al., Mitigating head motion artifact in functional connectivity MRI. Nat. Protoc. 13, 2801–2826 (2018).

21. T. D. Satterthwaite, et al., An improved framework for confound regression and filtering for control of motion artifact in the preprocessing of resting-state functional connectivity data. NeuroImage 64, 240–256 (2013).

22. R. Ciric, et al., Benchmarking of participant-level confound regression strategies for the control of motion artifact in studies of functional connectivity. NeuroImage 154, 174–187 (2017).

23. R. Kong, et al., Individual-specific areal-level parcellations improve functional connectivity prediction of behavior. Cereb. Cortex 31, 4477–4500 (2021).

24. E. Fedorenko, P.-J. Hsieh, A. Nieto-Castañón, S. Whitfield-Gabrieli, N. Kanwisher, New method for fMRI investigations of language: Defining ROIs functionally in individual subjects. J. Neurophysiol. 104, 1177–1194 (2010).

25. A. Yang, et al., Qwen3 technical report. arXiv [Preprint] (2025). https://arxiv.org/abs/2505.09388.

26. E. G. Wilcox, T. Pimentel, C. Meister, R. Cotterell, R. P. Levy, Testing the predictions of surprisal theory in 11 languages. Trans. Assoc. Comput. Linguist. 11, 1451–1470 (2023).

27. J. Theiler, S. Eubank, A. Longtin, B. Galdrikian, J. D. Farmer, Testing for nonlinearity in time series: The method of surrogate data. Physica D 58, 77–94 (1992).

28. D. Prichard, J. Theiler, Generating surrogate data for time series with several simultaneously measured variables. Phys. Rev. Lett. 73, 951–954 (1994).

