## Supplementary Information for "Interregional cofluctuations track linguistic predictability during naturalistic comprehension"

### SI Appendix

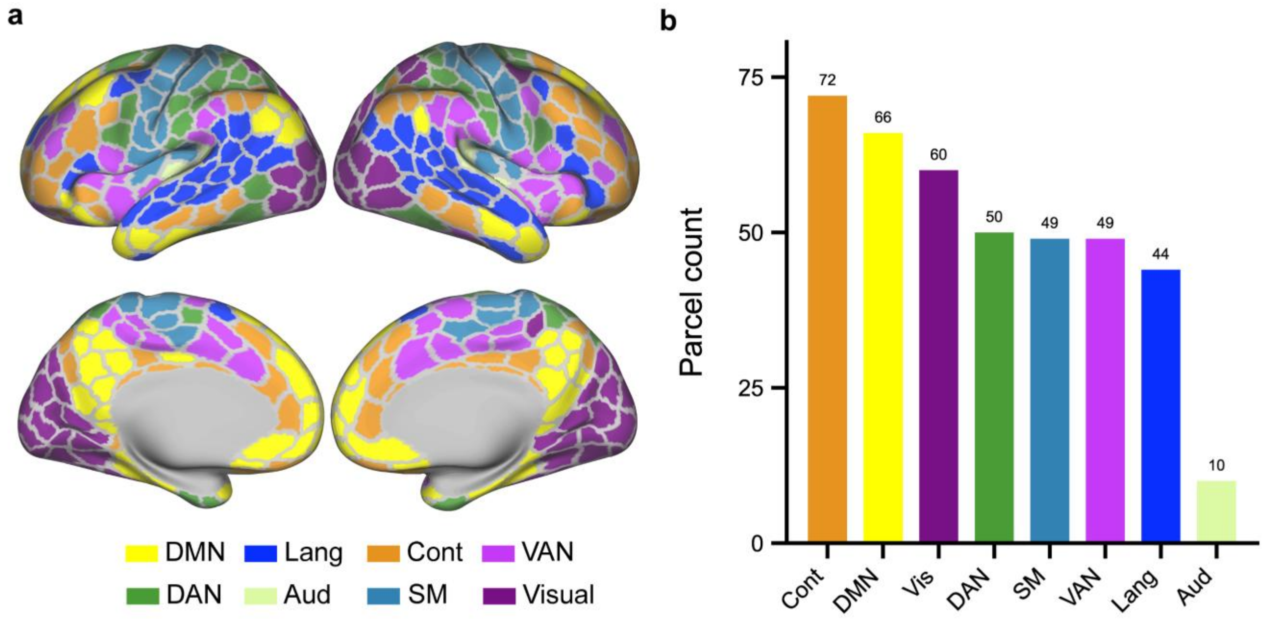


**Fig. S1. Cortical parcellation and functional network definition.**

a, Cortical surface map of the 400-parcel atlas, with parcels assigned to eight functional networks. Each parcel was assigned to one of eight functional networks: auditory (Aud), language (Lang), default mode (DMN), control (Cont), dorsal attention (DAN), ventral attention (VAN), somatomotor (SM), and visual (Vis). b, Number of parcels assigned to each functional network.

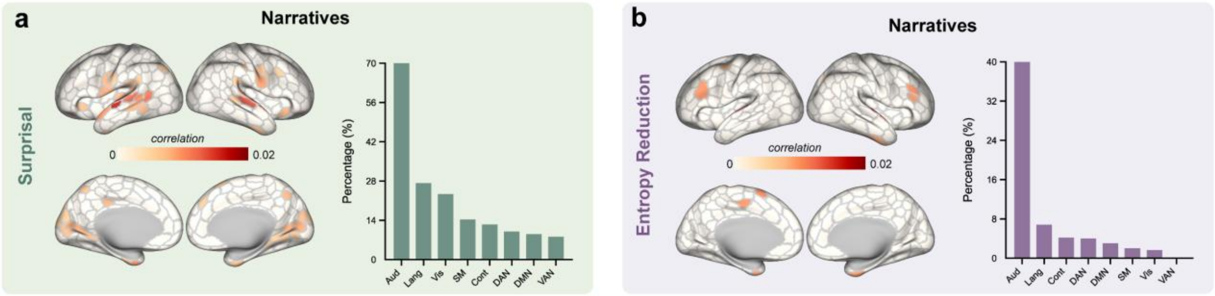


**Fig. S2. Selection of parcels for decoding semantic surprisal and entropy reduction in the Narratives dataset.**

The same analyses are shown as in Fig. 2, but for the Narratives dataset.

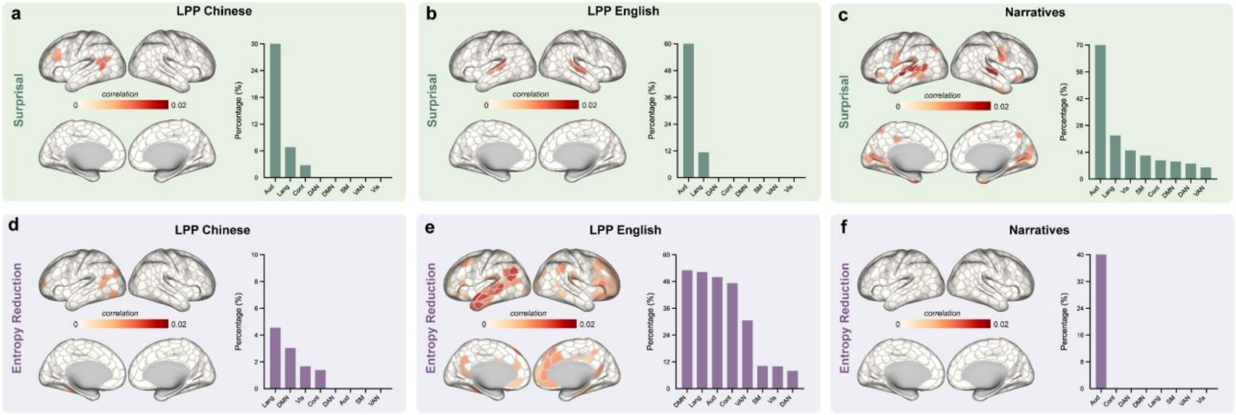


**Fig. S3. FDR-corrected significant encoding parcels.**

Same as Fig. 2, but showing parcels with significant encoding effects after FDR correction across all 400 parcels (FDR-$q < 0.05$).

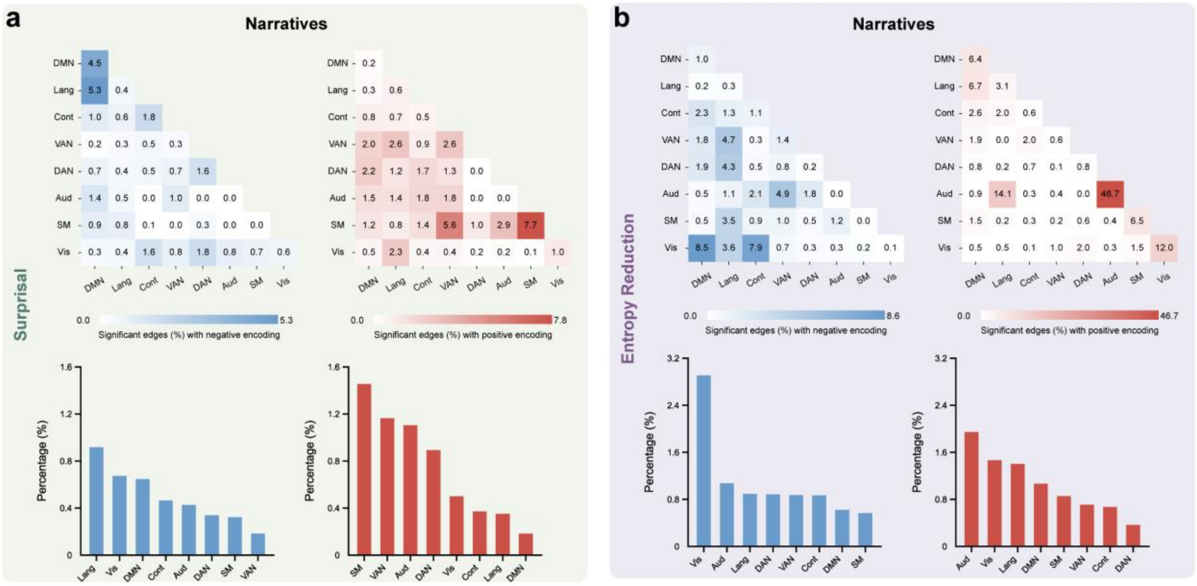


**Fig. S4. Selection of edges for decoding surprisal and entropy reduction in the Narratives dataset.**

The same analyses are shown as in Fig. 3, but for the Narratives dataset.

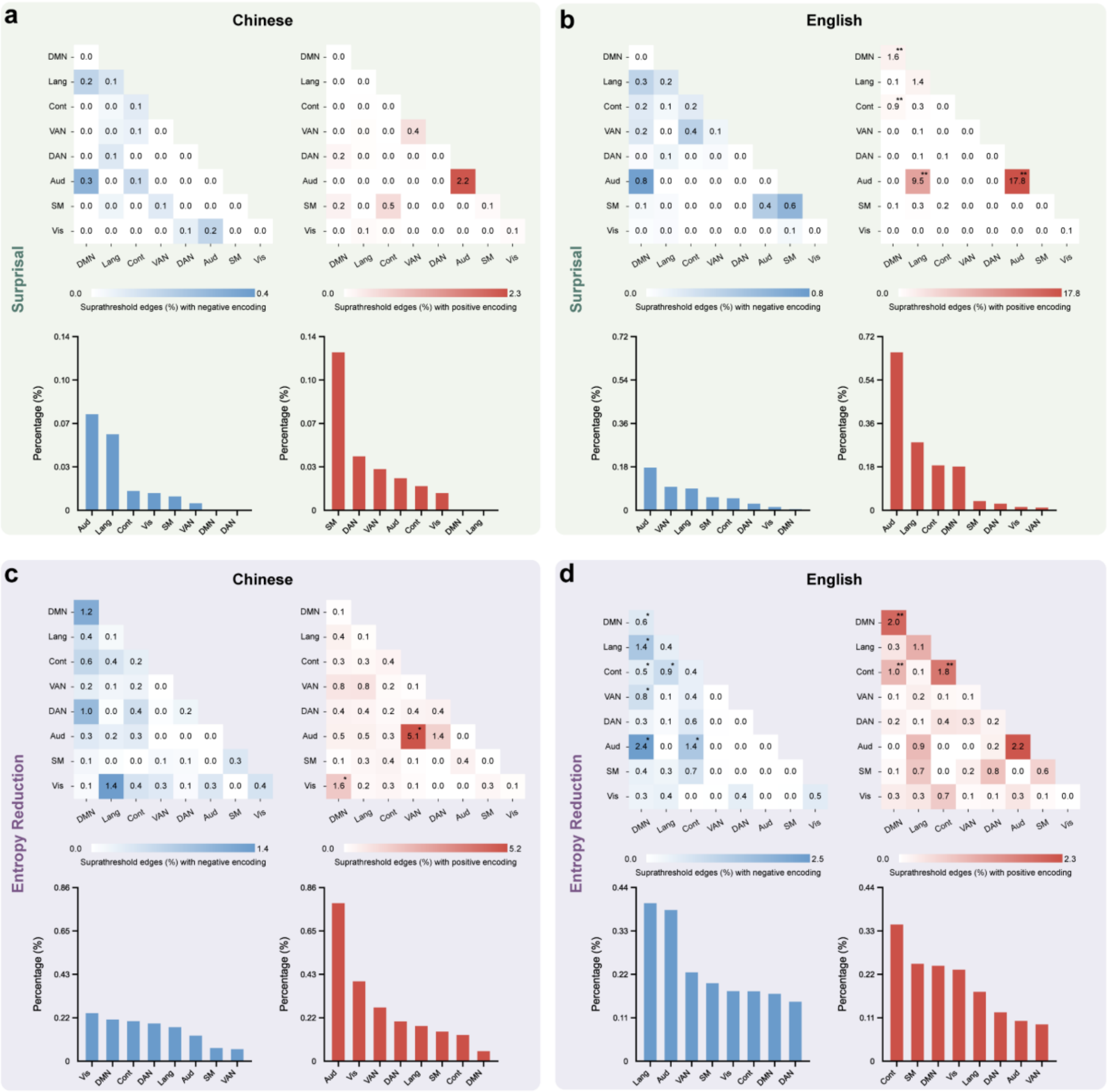


**Fig. S5. FDR-corrected significant network interactions in the LPP dataset.**

Same as Fig. 3, but showing network pairs in which the number of suprathreshold edges ($t > 3$) exceeded chance levels. Asterisks indicate statistically significant network pairs.

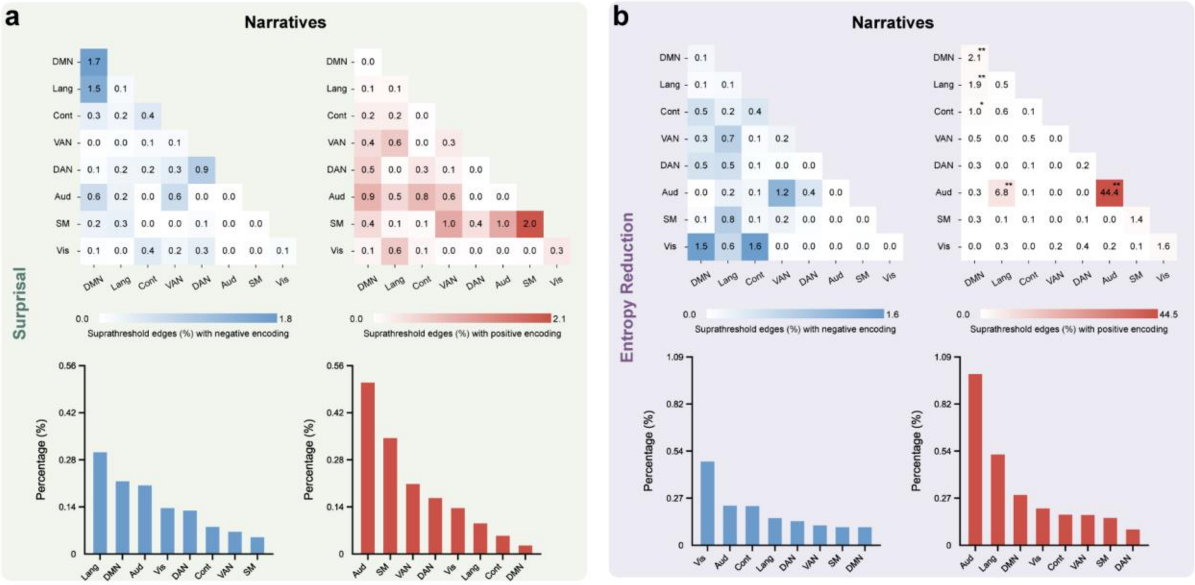


**Fig. S6. FDR-corrected significant network interactions in the Narratives dataset.**

Same as Fig. 3, but showing network pairs in which the number of suprathreshold edges ($t > 3$) exceeded chance levels. Asterisks indicate statistically significant network pairs.

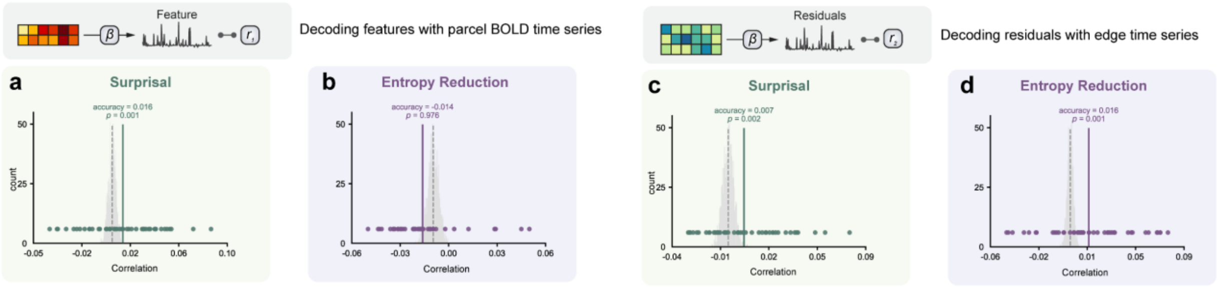


**Fig. S7. Complementary decoding of predictive measures by network dynamics in Narratives dataset.**

The same analyses are shown as in Fig. 4, but for the Narratives dataset.

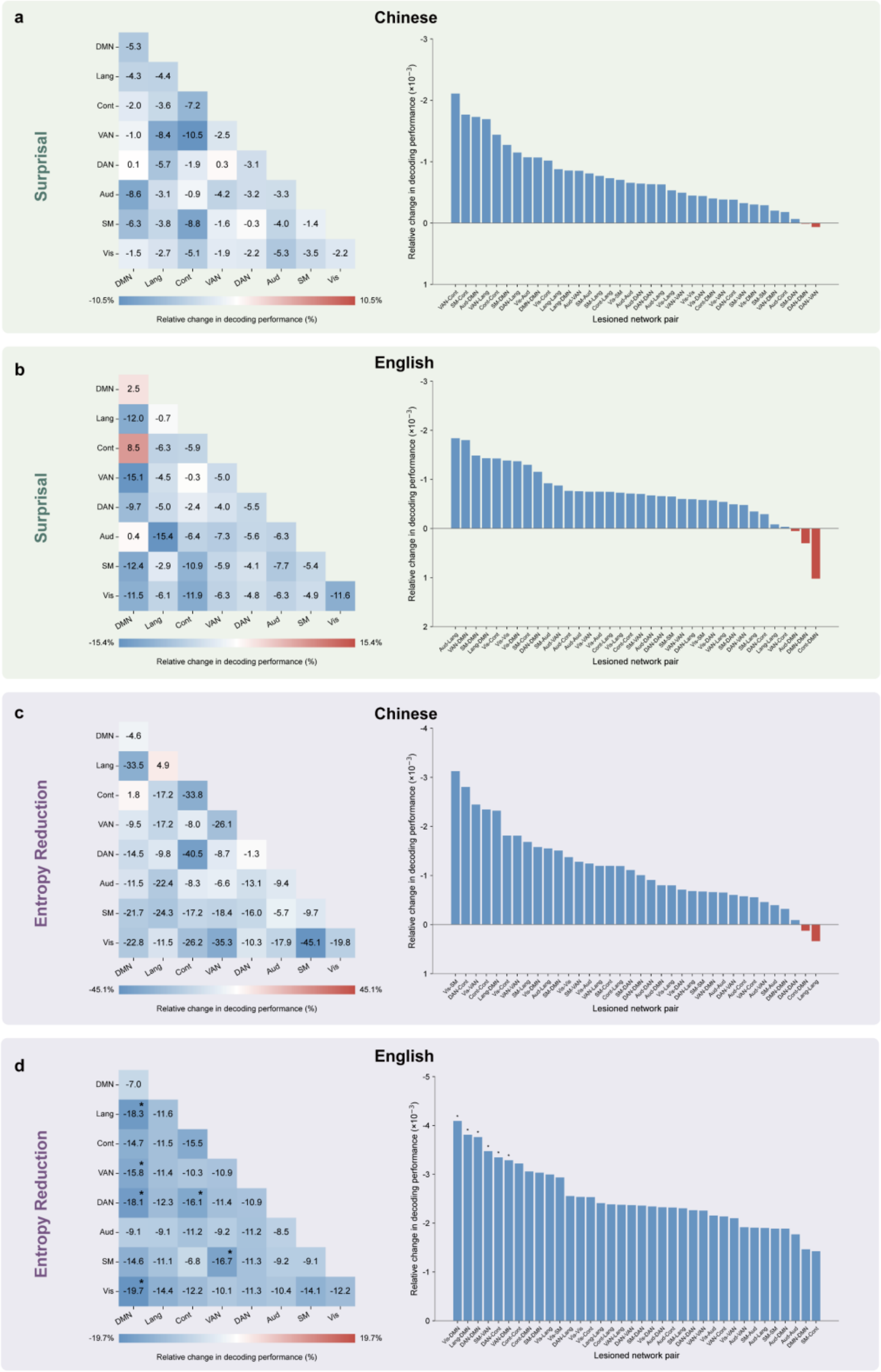


**Fig. S8. Network-pair perturbation analysis of network interactions for linguistic predictability in LPP datasets.**

Panels a–d show perturbation effects for Chinese surprisal (a), English surprisal (b), Chinese entropy reduction (c), and English entropy reduction (d) in the LPP datasets. Heatmaps and bar plots summarize changes in decoding accuracy after network-pair perturbation. Bar plots show the difference in decoding accuracy between the perturbed and baseline models. Larger reductions indicate a greater contribution of the perturbed network pair to decoding residual linguistic predictability beyond parcel-wise BOLD activity.

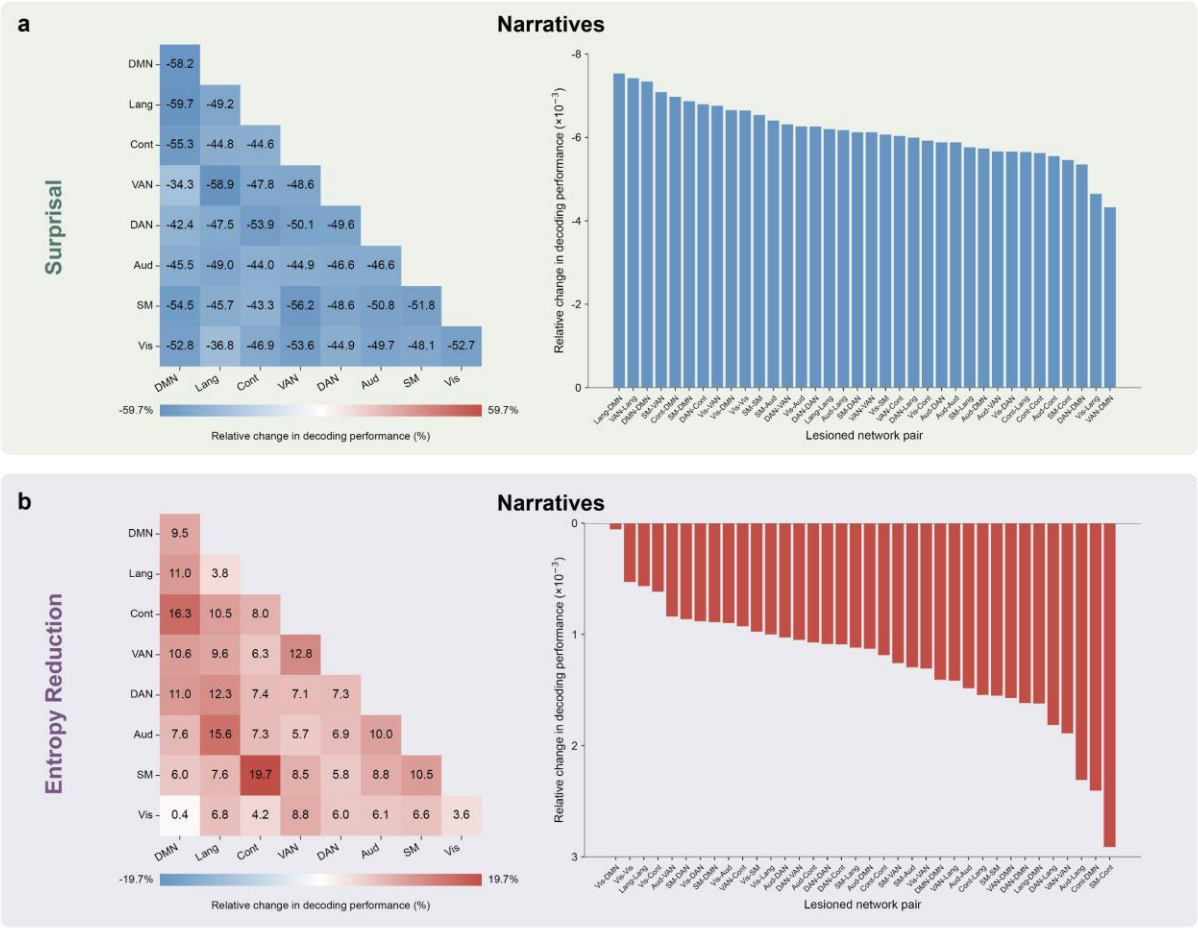


**Fig. S9. Network-pair perturbation analysis of network interactions for linguistic predictability in the Narratives dataset.**

Heatmaps and bar plots are defined as in Fig. S8.
